# FnBP-c, a fibronectin-binding adhesin of *Staphylococcus chromogenes*, mediates β1 integrin-dependent host cell invasion, and the intracellular niche protects against antibiotic killing

**DOI:** 10.64898/2026.11.30.770368

**Authors:** David W. Watson, Evan W. Stewart, Alexander A. Sheikh, Jessie Chao, Jeroen De Buck, Patrick J. Moynihan, Jennifer L. Guthrie, David E. Heinrichs

## Abstract

*Staphylococcus chromogenes* is a bovine-adapted, coagulase-negative staphylococcal species that is one of the most frequently isolated bacteria from milk and intramammary infections in dairy herds worldwide. Such infections may be difficult to detect and can persist despite appropriate antimicrobial treatment. Conceivably, one way this could be achieved is through an intracellular lifestyle in epithelial and/or endothelial cells. Here we characterize strain dependent invasion of cultured mammalian cells of both human and bovine origin. Across all four cell lines, a subclinical mastitis isolate showed the highest level of invasion of the six isolates examined, and invasion was higher when bacterial cells were grown to exponential phase versus stationary phase. We further show that invasion required host β1 integrin and FAK signaling, as perturbation of either host protein dramatically reduced invasion. Importantly, we demonstrated that invasion was initiated by a fibronectin binding protein, herein termed FnBP-c, whose gene is present in 338 of 439 (77.0%) of *S. chromogenes* genomes examined. Expression of FnBP-c in an invasion-deficient *S. aureus* Δ*fnbAB* strain robustly restored the ability of this strain to both bind fibronectin and invade host cells. Invasion of host cells by *S. chromogenes* was shown to protect against killing by antibiotics used in mastitis control, indicating host cell invasion could contribute to the persistent nature of *S. chromogenes* in the bovine teat, udder and mammary gland.

**IMPORTANCE:** Many bacteria, commensals and pathogens alike, persist despite antibiotic treatment underscoring the need to identify factors that promote persistence, including those that participate in intracellular survival. Non-*aureus* staphylococci are the most frequently isolated bacteria from bovine milk around the globe and, among these, *Staphylococcus chromogenes* is among the most prevalent. Here, we describe a previously uncharacterized gene in *S. chromogenes*, encoding a surface protein that binds fibronectin and allows for invasion into epithelial, endothelial and fibroblast cells which can, thus, act as non-professional phagocytes. This invasion allows the bacteria to be protected from exposure to antibiotics and, presumably, some immune defence mechanisms of the host. These findings in cultured cells reveal a mechanism by which this surface protein shapes host cell interactions.

## INTRODUCTION

Bovine mastitis remains one of the most important infectious diseases affecting dairy cattle, with many consequences that impact animal welfare, antimicrobial use, milk quality, and farm profitability (1–3). Inflammation of the mammary gland may present as overt clinical disease or as subclinical intramammary infection, with the latter being particularly problematic because it can persist without obvious signs while still reducing milk production and negatively impacting milk quality by increasing somatic cell counts (4–6). Staphylococci are among the most frequently isolated bacterial agents of mastitis and although *Staphylococcus aureus* has historically received the greatest attention because of its capacity to cause chronic and recurrent infections, non-aureus staphylococci are now recognized as important and heterogeneous contributors to both clinical and sub-clinical bovine mastitis (3, 7).

Among the staphylococci *S. chromogenes* is one of the most prevalent coagulase-negative staphylococcal species (CoNS) associated with subclinical mastitis in dairy cattle. Isolation of *S. chromogenes* from milk is commonly associated with elevated somatic cell counts and some infections can be persistent (8). Its persistence suggests that the species possesses traits that enable survival in the mammary gland environment (9, 10). CoNS have historically been treated as a relatively uniform diagnostic category of bacteria despite a growing body of evidence demonstrating that distinct CoNS species, and even strains of the same species, differ markedly in their capacity to cause infection. Fortunately, with methodologies that include MALDI-ToF MS (11), identification of bovine-associated CoNS has been improved.

A central challenge in understanding staphylococcal mastitis is explaining how bacteria withstand host defences and antimicrobial treatment. Adhesion to host tissues is an early and essential step in colonization, biofilm formation, and host cell invasion (12, 13). For staphylococci, adhesion is mediated in large part by cell wall anchored surface proteins including microbial surface components recognizing adhesive matrix molecules (MSCRAMMs) (14, 15). These adhesins bind host extracellular matrix proteins and cell surface molecules thereby promoting close contact with host tissues and, in some cases, triggering internalization by non-professional phagocytic cells (16–19). The best characterized model for staphylococcal host cell invasion comes from studies of *S. aureus*. Although *S. aureus* has been traditionally viewed as an extracellular pathogen it can invade a broad range of non-professional phagocytic cells including epithelial cells, endothelial cells, corneocytes, fibroblasts, and osteoblasts (14, 16, 20–26). This process is driven primarily by the fibronectin-binding MSCRAMM proteins FnBP-A and FnBP-B (27); fibronectin serves as a molecular bridge between the bacterium and the host fibronectin receptor α5β1 integrin (19). Engagement of this receptor promotes bacterial uptake through host signaling pathways that include focal adhesion kinase and cytoskeletal rearrangements (28).

In the context of bovine mastitis, intracellular invasion has several potential implications. Entry into mammary epithelial or endothelial cells may allow bacteria to evade immune clearance and establish a reservoir for recurrent infection. Intracellular localization may contribute to reduced antimicrobial efficacy depending on drug penetration, intracellular activity, and bacterial metabolic state. Invasion may also influence inflammation and tissue damage by altering host cell signaling and barrier function (29). While these possibilities have been explored extensively for *S. aureus*, far less is known about whether analogous mechanisms operate in *S. chromogenes*. Existing studies indicate that bovine-associated coagulase-negative staphylococci vary in their ability to adhere to and internalize within mammary epithelial cells. This supports the concept that invasion is a strain-level trait rather than a species-level trait (30). Moreover, extensive virulence gene profiling studies in non-*aureus* staphylococci point to a complex relationship between these species and the host as there was no clear link established between particular virulence factor genes and mastitis (31).

Here we investigated the ability of multiple *S. chromogenes* isolates to bind to and invade epithelial and endothelial cells and examined both the bacterial and the host determinants that influenced strain-dependent differences in invasion. We identified a fibronectin binding protein encoded by the highly invasive strain 4444 (SNUC-114). When expressed heterologously in a Δ*fnbAB S. aureus* background, the protein was shown to be sufficient to promote fibronectin binding and host cell invasion. Finally, we demonstrate that the ability of *S. chromogenes* 4444 to invade otherwise non-phagocytic cells confers protection from antibiotic treatment. This study defines a previously unrecognized mechanism of *S. chromogenes* host cell invasion and provides a framework for understanding how strain-specific adhesins may contribute to persistence during colonization of the bovine host.

## RESULTS

### *S. chromogenes* exhibits strain dependent invasion of epithelial and endothelial cells

Due to the ability of *S. chromogenes* to cause subclinical mastitis infections that are often persistent, we reasoned that *S. chromogenes* may be able to avoid immune detection or killing in some way. To begin to explore this possibility a panel of *S. chromogenes* isolates were tested for their ability to bind and invade host cells. To this end the various strains of *S. chromogenes* were incubated with either HMEC-1 or HEK293T, which are well-characterized human endothelial and epithelial cells, respectively, that have previously been used for these types of investigations (24, 32, 33). Despite all strains binding to HMEC-1 and HEK293T cells equally (Figs. S1A and S1B), it was found that they displayed different invasive capabilities (Fig. 1A and B). Notably strains 4445 and 4446 appeared able to invade HEK293T cells at higher levels than HMEC-1 cells, and strain 4444 consistently invaded with the greatest proficiency across both host cell types (Fig. 1A and 1B).

**FIG 1:**
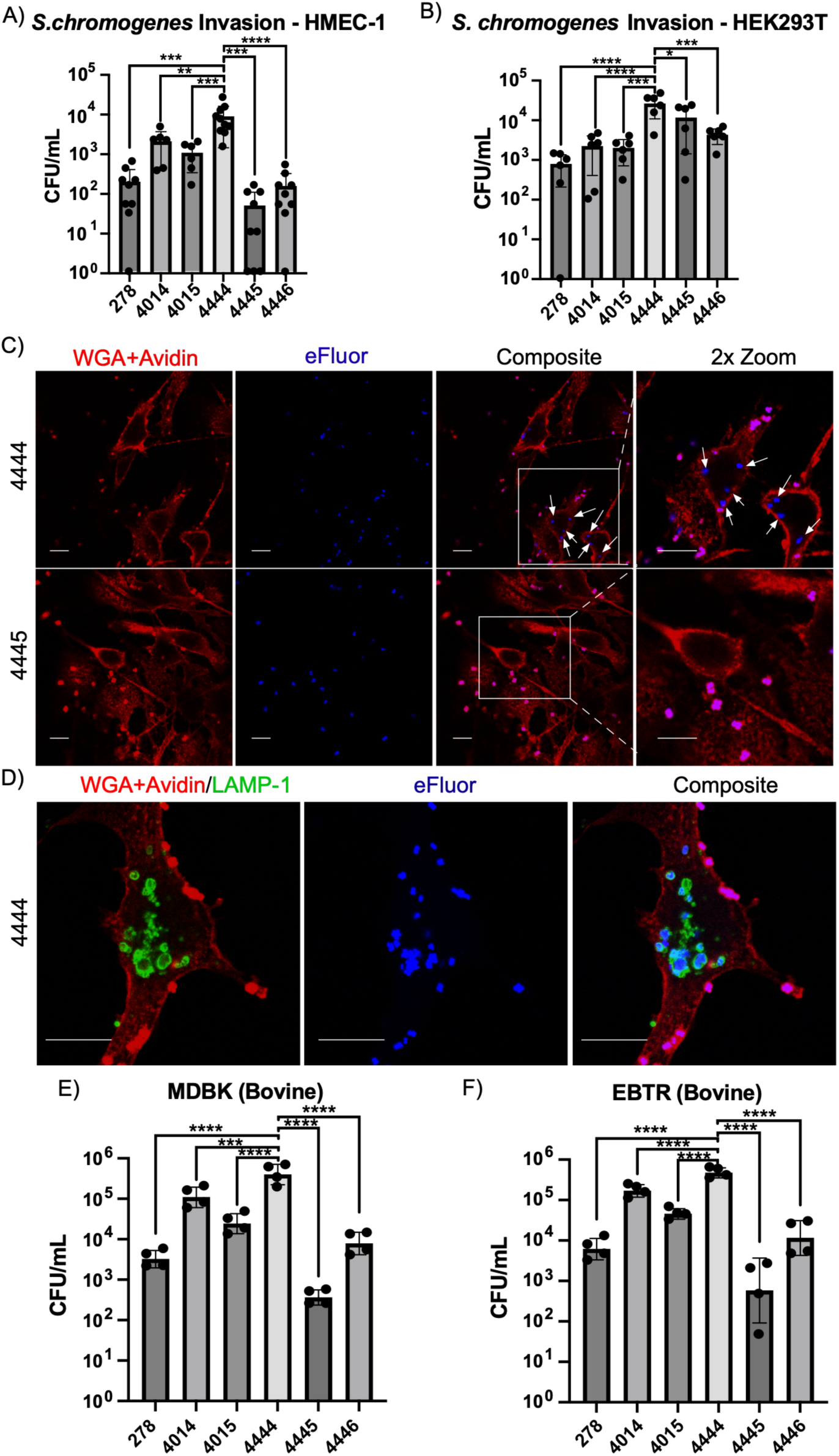
*S. chromogenes* invades epithelial and endothelial cells in a strain dependent manner. HMEC-1 (A) and HEK293T (B) cells were challenged with exponential phase *S. chromogenes* bacteria at an MOI of 20 for 30 min and the number of intracellular bacteria was determined following a 1-hour gentamicin treatment. The data are represented as the mean +/-SD where n=9 biological replicates for (A) and n=6 biological replicates for (B), statistical significance was determined using a one-way ANOVA with a Dunnet’s multiple comparison where * P<0.05, ** P<0.01, *** P<0.001, **** P<0.0001. In (C), confocal micrographs of HMEC-1 cells exposed to *S. chromogenes* strains 4444 and 4445 are shown. HMEC-1 cells were labelled with TMR-WGA (red) and exposed to *S. chromogenes* that were labeled with eFluor-670 (blue) and SE-biotin which allowed the remaining extracellular bacteria to be co-stained with TRITC-avidin (red). White boxes indicate the areas shown in the 2x zoom panels and white arrows point to intracellular *S. chromogenes.* (D) shows a confocal micrograph of *S. chromogenes* 4444 labeled with eFluor-670 (blue) within LAMP-1 (green) marked compartments inside an HMEC-1 cell labeled with TMR-WGA (red), bacteria remaining extracellular were co-stained with TRITC-avidin (red). Images in (C) and (D) images are representative of 3 independent experiments and scale bars are equal to 10 μm. Bovine cells MDBK (E) and EBTR (F) were challenged with exponential phase *S. chromogenes* as in panels (A) and (B). The data are represented as the mean +/-SD where n=4 biological replicates for (E) and n=4 biological replicates for (F), statistical significance was determined using a one-way ANOVA with a Dunnet’s multiple comparison where *** P<0.001, **** P<0.0001.

To confirm our assessment of cell invasion by *S. chromogenes* based on colony counts we also performed confocal fluorescence microscopy to visualize the interaction of the bacteria with host cells. Representative images of strains 4444 and 4445 are shown in Figure 1C, while the remaining strains are shown in Figure S2, and corroborate the notion that 4444 invades HMEC-1 cells at significant levels, whereas other strains may occasionally invade, but much less frequently. Furthermore, for *S. chromogenes* 4444, immunodetection of the integral membrane protein LAMP-1, a marker of late endosomes and lysosomes (34), reveals that the bacteria, once internalized, occupy a LAMP-1 positive membrane bound vacuole (Fig. 1D). Indeed, intracellular *S. chromogenes* 4444 is fully demarcated by LAMP-1 indicating that after invasion the *S. chromogenes* containing vacuole fuses with late endosomes and/or lysosomes within HMEC-1 cells, and that the bacteria do not appear to perturb this process.

The human cell lines HEK293T and HMEC-1 are classically used for investigations of bacterial binding and invasion. However, as *S. chromogenes* is a bovine-adapted species, it was important to investigate whether our findings using the aforementioned cell lines could be recapitulated using bovine cell lines. To achieve this, we repeated the above cell binding and invasion experiments using two bovine cell lines – MDBK cells and EBTR cells. MDBK cells are a bovine kidney epithelial cell line from a healthy adult steer, while EBTR cells are a bovine fibroblast-like cell line derived from the tracheal tissue of a normal embryonic bovine. We found that, as with the human cell lines, all strains bound to the bovine cells equally (Fig. S1C and D), and strain 4444 again demonstrated the highest level of invasion into both bovine cell types (Fig.1E and F).

### *S. chromogenes* binds the β1 integrin leading to FAK mediated internalization

Having established that *S. chromogenes* strain 4444 exhibits the highest host cell invasive capacity of the strains tested, we next sought to investigate the mechanism of invasion employed by this strain. For this purpose, the functionality of host cell proteins was perturbed pharmacologically to determine the pathways utilized by 4444. PF-573228 (hereafter referred to as PF57) was used to inhibit the signaling activity of FAK, which is recruited following integrin activation and is an important factor required for invasion of *S. aureus* into non-professional phagocytic cells (35). The response of the control strains *S. aureus* USA300 and isogenic Δ*fnbAB* (Fig. 2A and 2B) was consistent with published FAK dependence (36), confirming the inhibitor PF57 was active under these conditions. Moreover, inhibiting FAK resulted in an approximately 50-fold decrease in the invasion of 4444 in both HMEC-1 and HEK293T cells (Fig. 2A and 2B). Additionally, to elucidate the host cell surface target bound during invasion by 4444, the β1 integrin was targeted with a blocking antibody (clone P5D2). Like the PF57 treatment, blocking the β1 integrin with the P5D2 antibody resulted in significant decreases in the invasion by 4444 as well as a reduction of invasion by the control USA300 strain in both cell types (Fig. 2C and 2D). This demonstrates that 4444 invades host cells through the β1 integrin-FAK signaling pathway similar to *S. aureus* (19, 35). Notably, the low-level invasion of Δ*fnbAB* was not affected by the P5D2 antibody in either cell line but was reduced by PF57 (Fig. 2A-D). This could suggest the presence of an alternative binding target on host cells that also signals through FAK that allows for low level invasion by this strain. Nevertheless, these data show that *S. chromogenes* strain 4444 primarily invades HMEC-1 in a β1 integrin and FAK dependent manner.

**FIG 2:**
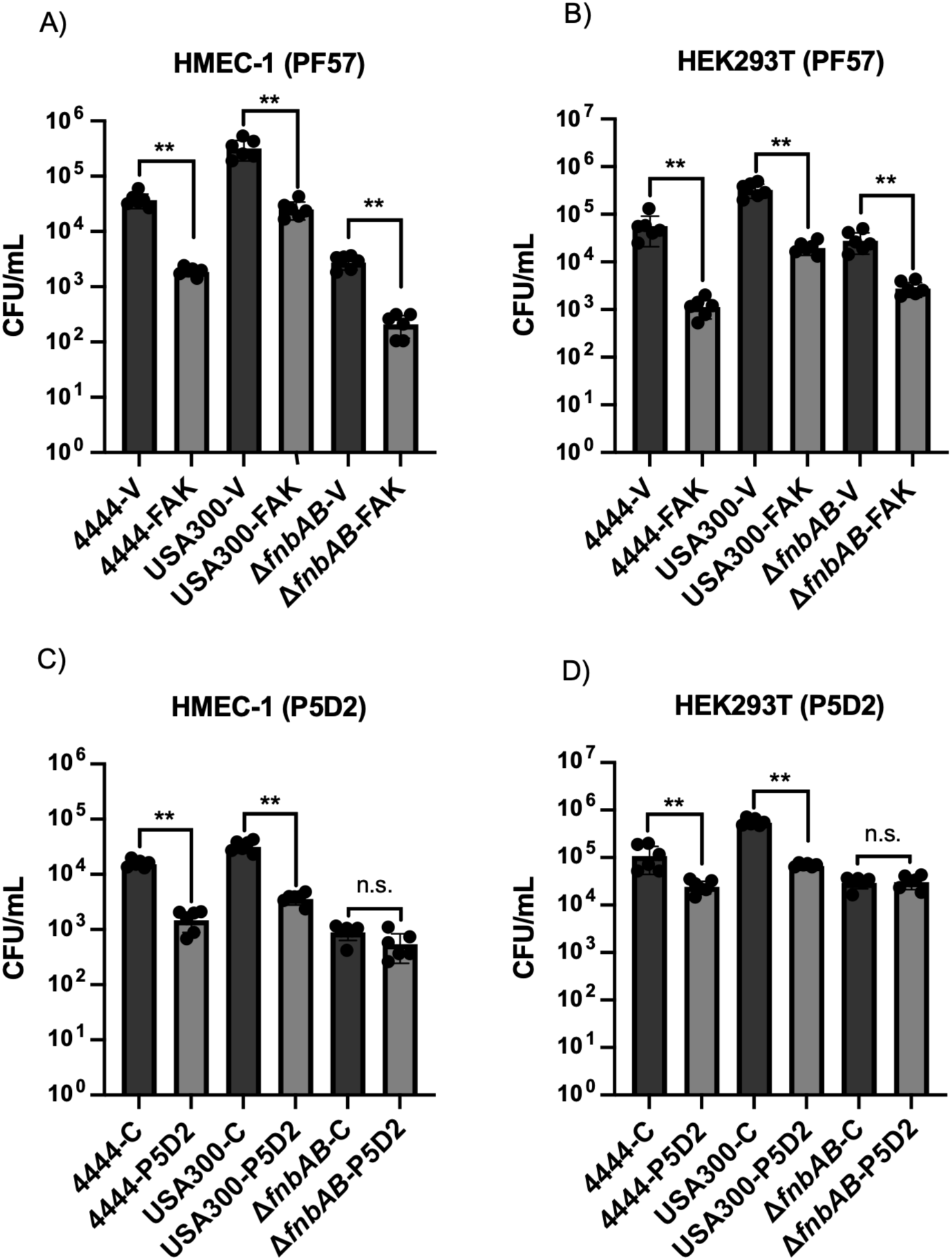
Invasion by *S. chromogenes* is mediated through binding of the β1 integrin and FAK signalling. In (A) and (B) cells were pre-treated with either PF57 (FAK inhibitor) at 20 μM or a vehicle control. In (C) and (D) cells were treated with the P5D2 antibody (β1 blocking) at 5% v/v or an isotype control. In all cases cells were treated for 30 min prior to challenge with exponential phase *S. chromogenes* 4444 at an MOI of 20 for 30 min and treatments were maintained throughout the experiment. The number of intracellular bacteria was enumerated following a 1-h gentamicin treatment. Data are shown as the mean +/-SD where n=6 biological replicates, statistical significance was determined using Mann-Whitney U tests where ** P<0.01.

### Identification of potential adhesins in *S. chromogenes*

With the knowledge that *S. chromogenes* 4444 can invade host cells in a β1 integrin and FAK dependent manner, we next wanted to identify the specific *S. chromogenes* protein(s) responsible for this phenomenon. To begin this inquiry genomic DNA was isolated and sequenced from the *S. chromogenes* mastitis isolates 4444, 4445, and 4446. Assuming the invasion phenotype was attributable to a cell wall anchored surface protein (or proteins), CDSs identified in the genomes were screened for the presence of a C-terminal LPXTG motif followed by hydrophobic region and basic tail, as well as an N-terminal Sec signal peptide. The genes identified by this analysis are listed in Table 1. Notably, there were two distinct predicted fibrinogen binding proteins with one of them being found in all 3 strains, while the other was unique to the invasive *S. chromogenes* 4444. Despite numerous attempts, we observed that the *S. chromogenes* isolates were refractory to transformation by plasmids, precluding our ability to construct gene mutations in the strains. As an alternate approach to define protein function, each of the predicted fibrinogen binding proteins were cloned and heterologously expressed in the invasion defective *S. aureus* Δ*fnbAB* strain. Protein expression was confirmed by isolating and running the cell wall anchored proteins of each strain on an SDS-PAGE gel which revealed novel protein bands, for three of the four clones, that are absent in the vector control (Fig. S3).

**Table 1.** Potential cell wall anchored proteins in *S. chromogenes*.

| **Name** | **Predicted domains** | **In 4444** | **In 4445** | **In 4446** |
|---|---|---|---|---|
| hypothetical protein BU641_10090 (SdrG-like protein) | Fibrinogen-binding domain 1/SDR-like Ig domain | PTG18735.1 (*sdrG*-44) | PTG57990.1 (*sdrG*-45) | PTG79048.1 (*sdrG*-46) |
| hypothetical protein BU641_10080 | Fibrinogen-binding domain 1/SDR-like Ig domain, Fibrinogen-binding domain 2 | PTG18733.1 | N/A | N/A |
| hypothetical protein BU641_07470 | Peptidase family M60 domain, putative mucin-binding domain, Ig domain | PTG20089.1 | PTG58202.1 | N/A |
| hypothetical protein BU641_07345 | Rib domains (multiple repeated) | PTG20068.1 | PTG60290.1 | PTG85050.1 |
| accessory Sec-dependent LPXTG-anchored adhesin | N/A | PTG22144.1 | N/A | N/A |
| hypothetical protein BU682_06610 | N/A | N/A | PTG59007.1 | N/A |
| hypothetical protein BU682_08685 | Bacterial TSP3 domain | N/A | PTG58248.1 | PTG83368.1 |
| hypothetical protein BU682_02340 | Rib domain, Ig domain (multiple repeated)/calcium-stabilized adhesin repeat | N/A | PTG60292.1 | N/A |
| accessory Sec-dependent LPXTG-anchored adhesin | N/A | N/A | N/A | PTG85955.1 |

Gene candidates from an *in silico* screen for potential surface anchored proteins in *S. chromogenes* strains 4444, 4445, and 4446. Candidate genes each encode a protein containing an N-terminal Sec or alternative signal peptide, a C-terminal LPXTG motif, followed by a hydrophobic region and basic C-terminal tail identified using SignalP and FIMO analyses.

### *S. chromogenes* FnBP-c binds fibronectin leading to β1- and FAK-dependent host cell internalization

The *S. aureus* Δ*fnbAB* host strain expressing the various recombinant *S. chromogenes* putative adhesins were used to determine their fibronectin binding capability, as *S. aureus* is known to invade non-professional phagocyte host cells using fibronectin binding proteins (24, 37). To accomplish this exponential phase cultures of each strain, grown with anhydrotetracycline (aTc) to induce gene expression, were added to fibronectin coated plates, washed and then stained with crystal violet to indirectly quantify the bound bacteria. This analysis revealed that WT *S. aureus* USA300 that expresses both known fibronectin binding proteins, used here as a positive control, bound the fibronectin coated plates proficiently (Fig. 3). In contrast, *S. aureus* Δ*fnbAB* carrying a vector control failed to bind at any of the fibronectin concentrations used here (Fig. 3). Importantly, Δ*fnbAB* carrying a plasmid encoding the BU641_10080 gene (p*fnbC*), which was present in strain 4444 but absent in strains 4445 and 4446, was able to bind fibronectin at levels comparable to WT *S. aureus* USA300 (Fig. 3). It was also observed expression of BU641_10090 from both strains 4444 (p*sdrG*44) and 4445 (p*sdrG*45), in the Δ*fnbAB* strain, conferred low levels of fibronectin binding that consistently measured above Δ*fnbAB* binding levels (Fig. 3). Due to the strong Fn-binding ability of protein BU641_10080, we named this protein FnBP-c (fibro<u>n</u>ectin <u>b</u>inding <u>p</u>rotein <u>c</u>hromogenes).

**FIG 3:**
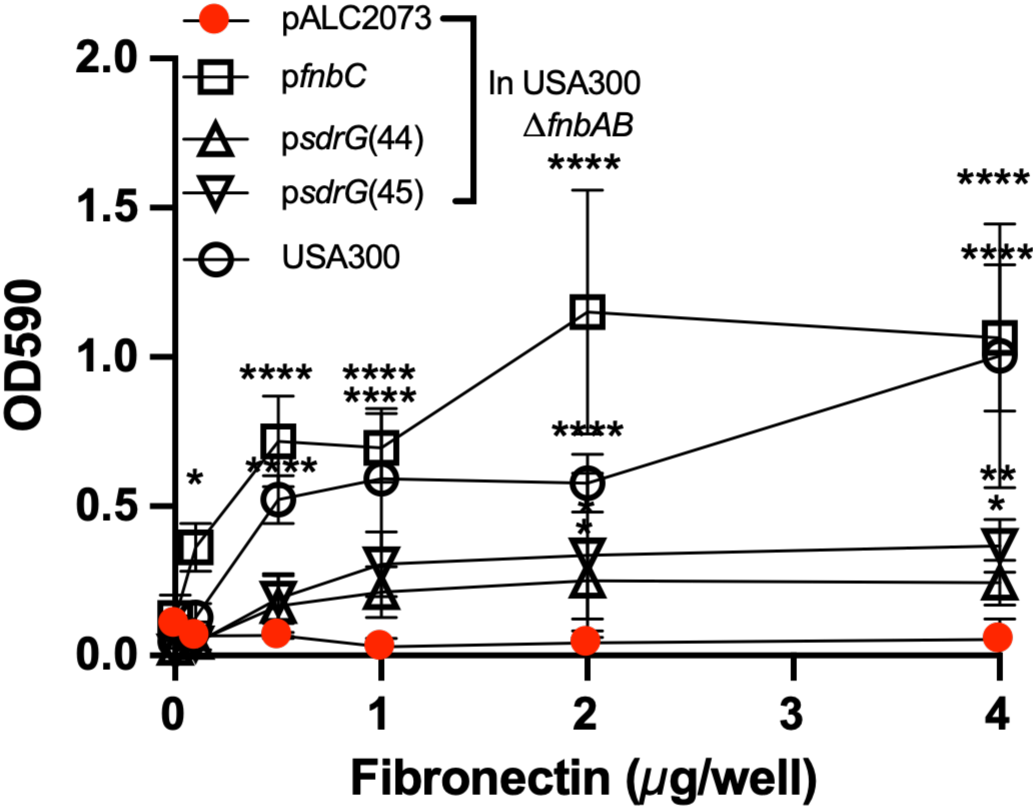
FnBP-c binds fibronectin. The amount of bacterial cell mass bound to the fibronectin-coated plates was determined by labeling with and extracting crystal violet from the bound bacteria and measuring the absorbance at 590 nm. Data are presented as the mean +/-SD where n=4 biological replicates, statistical significance was determined using a one-way ANOVA with a multiple comparison of each sample against the vector control with the same fibronectin concentration where * P<0.05, ** P<0.01, **** P<0.0001.

Having confirmed the fibronectin binding abilities of FnBP-c, and to a lesser extent BU641_10090 from both 4444 and 4445, we next sought to determine which, if any, of these proteins were sufficient to induce invasion of host cells. For this, invasion assays were performed using *S. aureus* Δ*fnbAB* heterologously expressing the *S. chromogenes* adhesins. Here it was found that expression of FnBP-c (from the cloned *fnbC* gene) was sufficient to induce an approximately 100-fold increase in the invasion of HMEC-1 cells, and a 50-fold increase in the invasion of HEK293T, MDBK, and EBTR cells as compared to the vector control (Fig. 4A-D). This observation confirmed that the expression of FnBP-c can indeed facilitate host cell invasion. Furthermore, use of the FAK inhibitor PF57 and anti-β1 integrin antibody also diminished host cell invasion by *S. aureus* Δ*fnbAB* expressing FnBP-c to levels comparable to vector control (Fig. 4E and 4F). Taken together these data indicate that FnBP-c promotes invasion of HMEC-1 cells through β1-integrin and FAK signalling, the same host proteins required for *S. chromogenes* 4444 HMEC-1 invasion.

**FIG 4:**
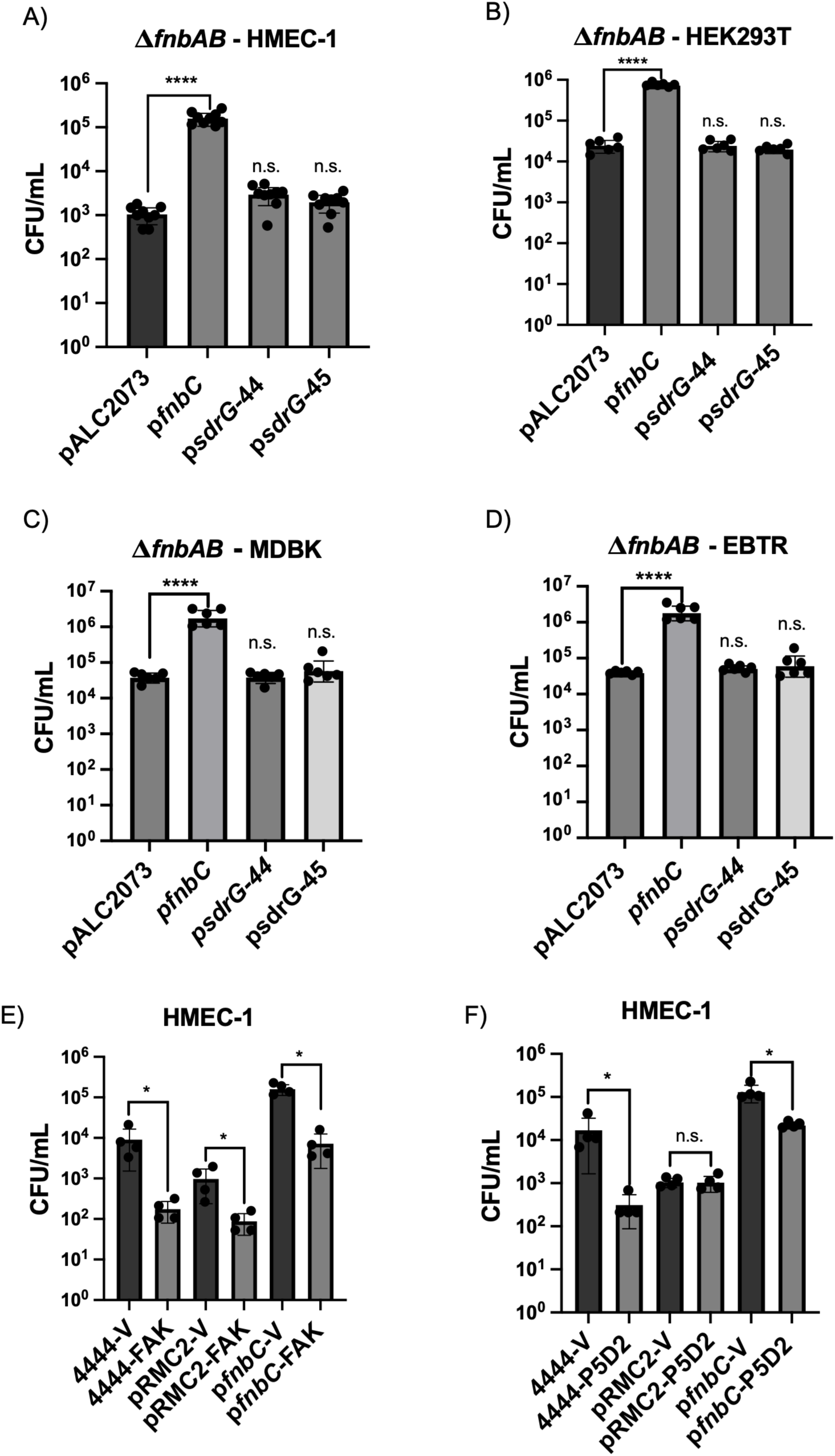
FnBP-c induces β1 and FAK mediated invasion of host cells. The *fnbC, sdrG-44, and sdrG-45* clones expressed in an *S. aureus* Δ*fnbAB* background were tested for their ability to invade either HMEC-1 (A), HEK293T (B), MDBK (C), or EBTR (D) cells compared to a vector control. Bacteria were added to cells for 30 min followed by a 1-h gentamicin treatment after which intracellular bacteria were enumerated. Data are shown as the mean +/-SD where n=9 biological replicates for (A), n=6 biological replicates for (B), (C), and (D) and statistical significance was determined using a one-way ANOVA with Dunnett’s multiple comparison where ****P<0.0001. HMEC-1 cells were treated for 30 min with either PF57 at 20 μM (FAK inhibitor) or a vehicle control in (E), or with the P5D2 antibody (β1 blocking) at 5% v/v or an isotype control in (F), prior to bacterial challenge at an MOI of 20 for 30 min. All treatments were maintained throughout the experiment, and the number of intracellular bacteria was enumerated following a 1-h gentamicin treatment. Data are shown as the mean +/-SD where n=4 biological replicates for (E) and (F), statistical significance was determined using Mann-Whitney U tests where * P<0.05.

### Structure-based modeling of FnBP-c

To determine whether FnBP-c had characteristics typical of a fibronectin-binding protein, we submitted the protein to Interproscan, revealing several conserved domains (Fig. 5A). This included an N-terminal YSIRK-type signal peptide (residues 8–41), a bipartite A region comprising the N2 (223–371) and N3 (382–523) subdomains, a putative fibrinogen-binding site, and a C-terminal LPXTG cell-wall sorting signal (1000–1004). Between the A region and the LPXTG motif is a 208-residue (537–744) disordered region of the protein. This region does, however, possess an acidic array of six repeat sequences, R1 to R6, with divergent and low similarity to the fibronectin-binding D-repeat sequences of *S. aureus* FnBP-A/B. The repeats are spaced closely such that consecutive units overlap. R1, R2 and R3 share only 33% mean pairwise identity, whereas R4, R5 and R6 form a near-identical tandem block at 87% identity (Fig. 5B). When mapped onto the protein sequence of fibronectin ^2-5^F1, they form a tandem β-zipper structure (Fig. 5C) akin to that described for FnBP-A/B binding with fibronectin (38, 39). The motif that engages the ^4^F1 module retains recognizable identity across all six repeats, whereas the motif engaging ^3^F1 differs between the two groups. To determine if each repeat was likely to be able to engage fibronectin, each repeat was modelled in complex with the four N-terminal type-1 modules of the protein (^2^F1–^5^F1; Fig 5C,D). In all six models the repeat is predicted as an extended, largely unstructured chain that runs antiparallel to the fibronectin module array, contacting all four modules in turn, with its ^5^F1 motif at the ^5^F1 module and its ^2^F1 motif at the ^2^F1 module (Fig. 5B,C). Per-residue confidence is high throughout the models (Fig. 5D).

**FIG 5.**
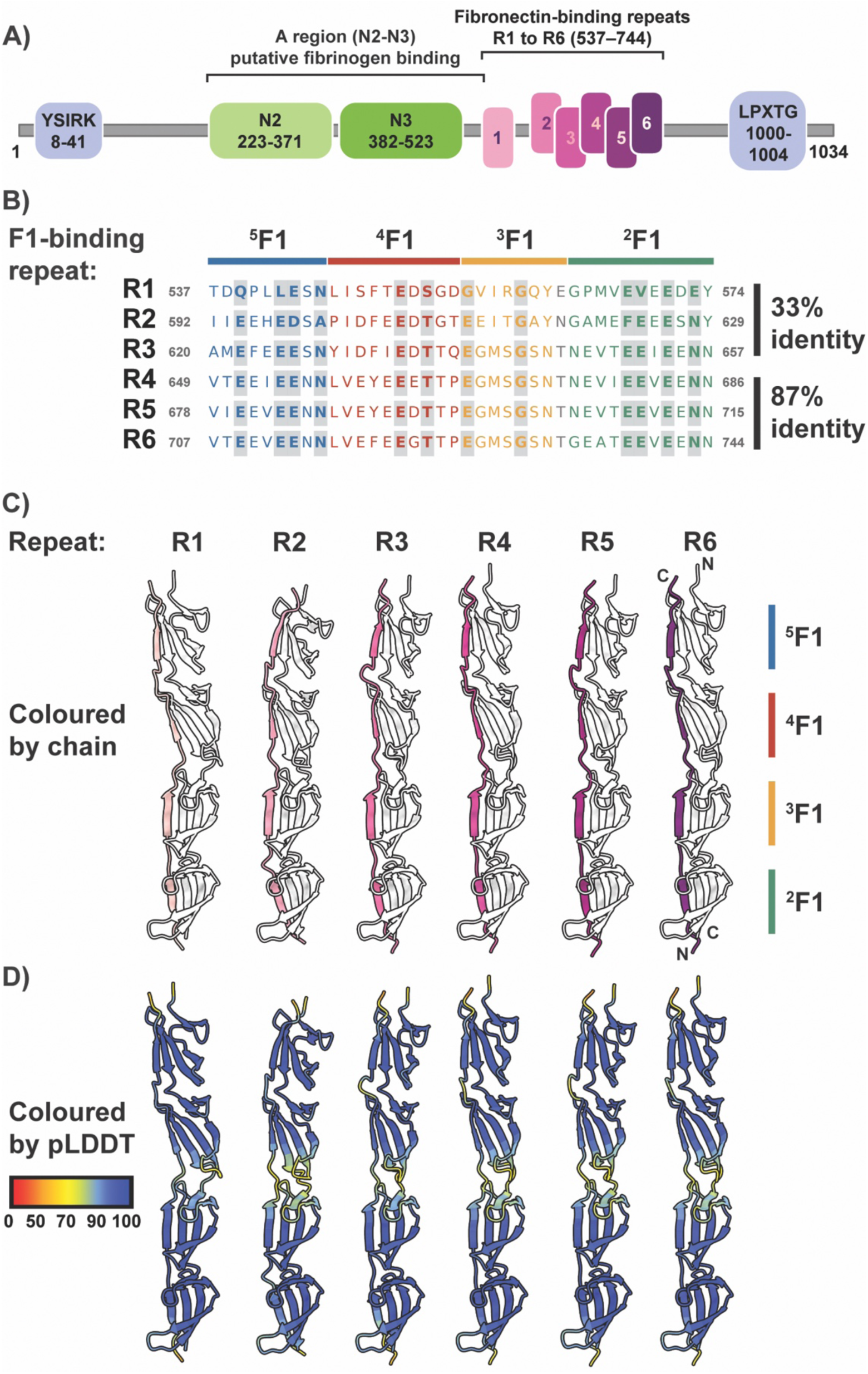
Structure-based modeling of FnBP-c. (A) Domain organisation of FnBP-c (1034 residues). YSIRK-type signal peptide (blue), the bipartite A region comprising subdomains N2 and N3 (green) carrying the putative fibrinogen-binding site, the six fibronectin-binding repeats R1–R6 (537–744; pink to purple, numbered), and the LPXTG cell-wall sorting signal (blue). Residue ranges are given for each feature. (B) Alignment of the six 38-residue repeats, numbered by residue. Letters are coloured by which fibronectin type-1 module each motif engages (^5^F1 blue, ^4^F1 red, ^3^F1 orange, ^2^F1 green; bars above). Shaded columns mark conserved positions. Brackets at right give mean pairwise identity within R1–R3 and within R4–R6. (C) AlphaFold2-multimer models of each repeat in complex with fibronectin type-1 modules 2–5, coloured by chain: fibronectin white, repeat in the colour used for that repeat in (a). Chain termini are labelled N and C; the two chains run antiparallel. The key at right indicates the order of the four fibronectin modules along the complex. (D) The same six models coloured by per-residue pLDDT (scale bar: 0–100).

### Invasion by *S. chromogenes* is growth phase dependent

As a staphylococcal fibronectin binding protein, it is conceivable that FnBP-c would be subject to regulation like that experienced by FnBP-A and FnBP-B in *S. aureus*, which are expressed in a growth phase dependent manner by the accessory gene regulator (*agr*) quorum sensing system (40). The *fnbA/B* genes in *S. aureus* are also positively regulated by the SaeRS two-component regulatory system, which is a negative regulator of *agr* (41). While genes encoding the toxin-regulating SaeRS two-component regulatory system were notably absent in *S. chromogenes*, the species does possess *RNAIII*/*agrBDCA* genes for a quorum sensing system (42). To begin to investigate FnBP-c regulation in *S. chromogenes*, invasion assays were performed as before utilizing both exponential phase as well as stationary phase bacterial cultures. As previously observed for *S. aureus*, *S. chromogenes* 4444 had significantly less invasion when grown to stationary phase versus exponential phase (Fig. 6).

**FIG 6.**
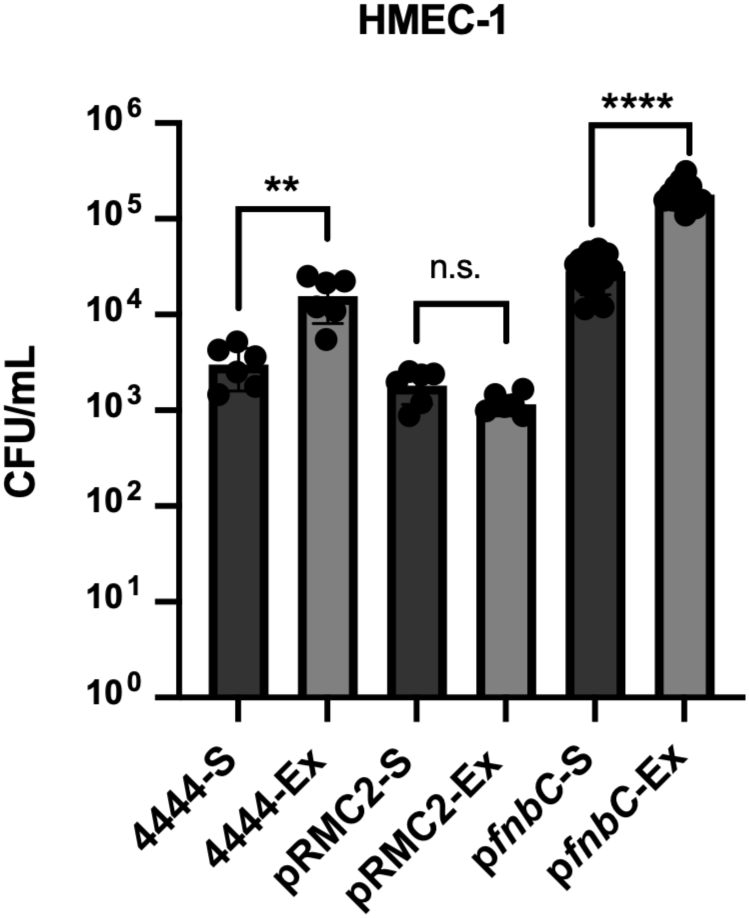
Growth-phase dependent invasiveness of *S. chromogenes*. The differential ability of bacterial strains to invade HMEC-1 cells when grown to either stationary (s) or exponential (ex) phase. Bacteria were added to the HMEC-1 cells for 30 min followed by a 1-h gentamicin treatment after which intracellular bacteria were enumerated. Data are presented as the mean +/-SD where n=6 biological replicates, statistical significance was determined using Mann-Whitney U tests where **P<0.01, and ****P<0.0001.

### Invasion of eukaryotic cells can protect *S. chromogenes* from antibiotic killing

Conceivably, the ability of *S. chromogenes* to invade and survive within host epithelia and endothelia provides the bacteria with a niche where they are protected from attack by the extracellular factors of the host immune system or from antibiotic challenge. To begin to investigate this possibility a selection of clinically-relevant antibiotics, including intramammary formulations (Masti-Clear, Cefa-Lak, Spectramast LC), was tested against *S. chromogenes* 4444 to determine their MICs (Fig. 7A). Next, we performed invasion assays with the following adjustment: after the gentamicin treatment, the additional antibiotics to which *S. chromogenes* 4444 was sensitive were added to intact but infected monolayers. As a positive control HMEC-1 cells containing *S. chromogenes* 4444 were also permeabilized with a low dose of Triton X-100 in the presence of antibiotics as we reasoned this would ablate the barrier of the host cell membrane. This investigation found that 3 hours of treatment with lincomycin, erythromycin or augmentin all resulted in significant bacterial killing when host cells were permeabilized, whereas the bacteria within intact unpermeabilized HMEC-1 cells were protected (Fig. 7B). Notably, the 3-hour cephalexin, ceftiofur, and cephapirin treatments did not show a significant difference in bacterial survival between intact or permeabilized cells (Fig. 7B). However, when these treatments were extended to 6 hours, the bacteria within host cells remained protected, while those within the permeabilized cells were killed by each of the drugs (Fig. 7C). These data demonstrate that many of the antibiotics used to treat *S. chromogenes* infections are unable to eliminate intracellular bacteria indicating the intracellular niche may protect *S. chromogenes* during colonization/infection.

**FIG 7.**
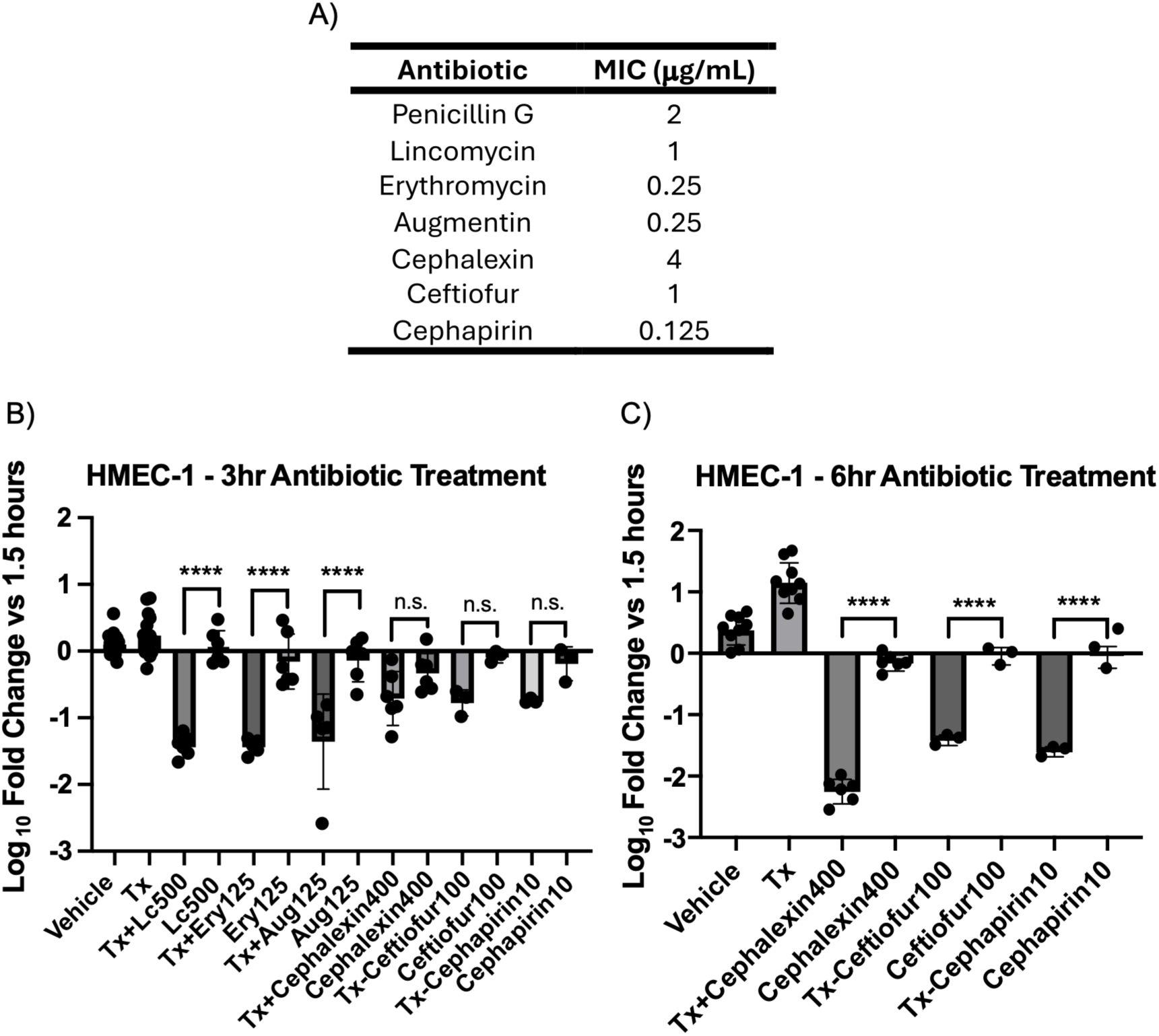
Invasion protects *S. chromogenes* from antibiotic challenge. (A) shows the MIC of clinically relevant antibiotics against *S. chromogenes* 4444 when grown in MHB. MIC values are presented as the modal value where n=3 biological replicates. In (B) and (C) HMEC-1 cells were challenged with *S. chromogenes* 4444 for 30 min followed by a 1-h gentamicin treatment, the HMEC-1 cells were then treated with antibiotics and compared to cells treated with a combination of corresponding antibiotic along with 0.01% Triton X-100. Bacteria were enumerated after either 3 h (B) or 6 h (C) of antibiotic treatment and data were presented as the mean +/-SD where n=6-12 biological replicates for (B) and n=6 biological replicates for (C). Statistical significance was determined using a one-way ANOVA with a Sidaks multiple comparison where ****P<0.0001.

### Phylogenetic distribution and conservation of *fnbC* in *S. chromogenes*

To determine the prevalence and conservation of *fnbC* within *S. chromogenes*, a collection of 439 publicly available genomes was analyzed for the presence of the *fnbC* gene and its distribution across the species phylogeny. It was found that *fnbC* was present in 338 of 439 (77.0%) genomes examined and was highly conserved, with a mean pairwise nucleotide identity of 99.2% (SD, 1.3%; range, 93.0–100%). *S. chromogenes* lineage assignment identified four lineages, each corresponding to a monophyletic clade in the core-genome phylogeny. *fnbC* showed a lineage-associated distribution, with all 101 genomes in lineage 2 lacking the gene, whereas it was present in every genome comprising the remaining three lineages (Fig. 8).

**FIG 8.**
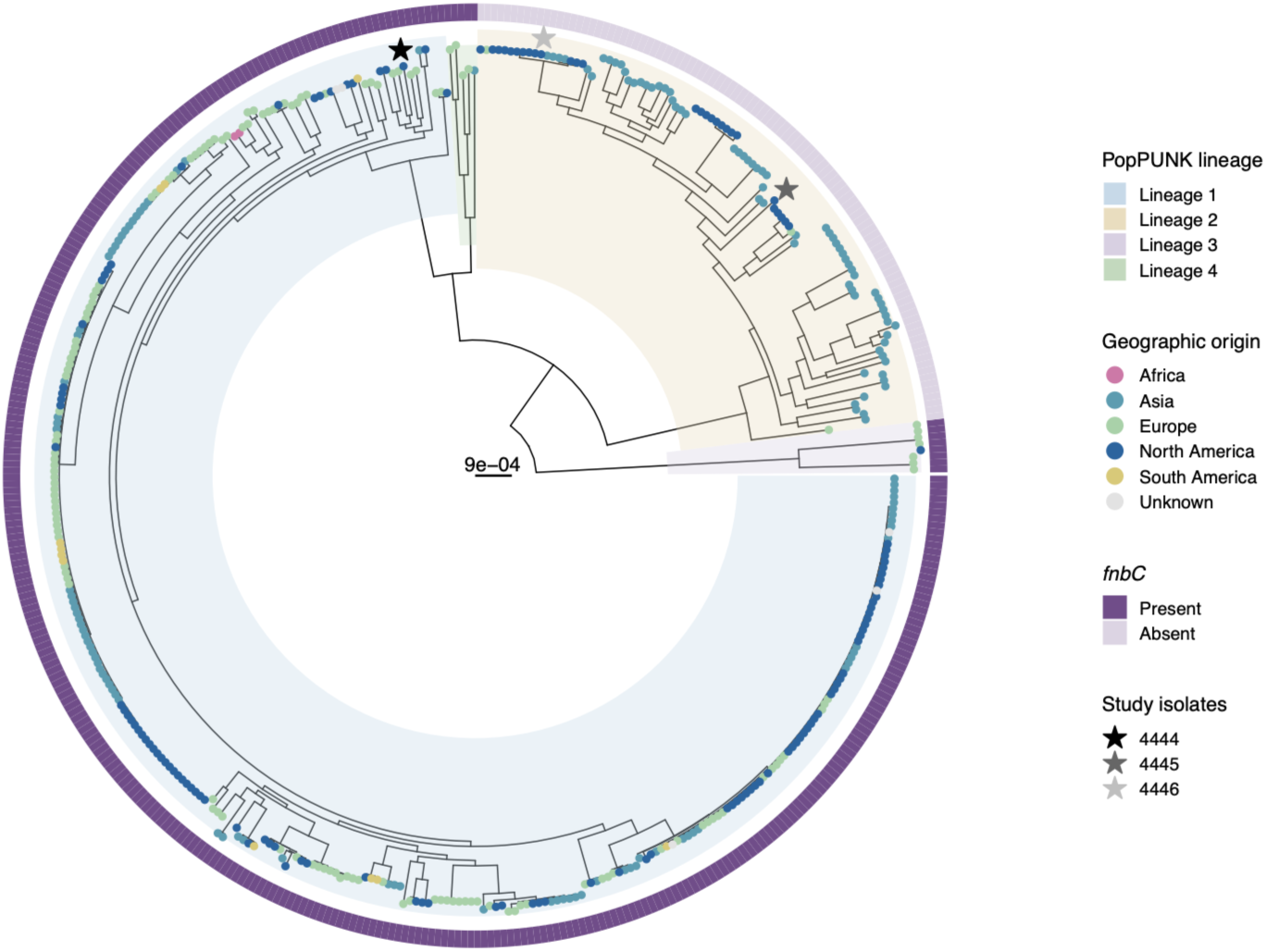
Phylogenetic distribution of *fnbC* among *S. chromogenes* genomes. Maximum-likelihood phylogeny of 439 *S. chromogenes* genomes inferred from a recombination-masked core-genome alignment of 1,687,292 bp generated using Bactopia’s pangenome workflow (v4.1.0). Tree was midpoint rooted and visualized in R (v4.5.2) using the ggtree package (84). Geographic region of isolate origin, obtained from SRA metadata, is indicated by tip color, and PopPUNK lineage assignments are shown by shaded regions. Study isolates are denoted by stars. Presence of *fnbC*, determined by read mapping and ≥95% reference sequence coverage, is represented in the outer ring. The scale bar represents the number of nucleotide substitutions per site.

Given the lineage-specific distribution of *fnbC*, the genomic context of the gene was investigated across the genome collection. In the long-read assemblies, *fnbC* was located on the chromosome between genes encoding a cation diffusion facilitator family transporter and a response regulator transcription factor. These flanking genes were also identified at the corresponding locus across all genomes in the study. In genomes lacking *fnbC*, including the poorly invasive 4445 and 4446 strains experimentally tested in this study, the two flanking genes were adjacent on the same contig, with the *fnbC* sequence absent between them, consistent with a possible loss of the gene from the conserved chromosomal locus. Assemblies in which the locus was fragmented across contigs could not be resolved.

## DISCUSSION

Coagulase negative staphylococcal species were historically viewed as a relatively uniform group of minor mastitis pathogens, but they are now recognized as important causes of bovine mastitis, particularly sub-clinical disease. Among these bacteria, *S. chromogenes* is frequently associated with bovine intramammary infection (3, 43–45). Such infections may be difficult to detect and can persist despite antimicrobial treatment (46). The chemotherapeutic interventions to treat infection result in associated production losses (4). Here, we show that *S. chromogenes* strain 4444 invades non-professional phagocytic cells lines of both human and bovine origin, through a pathway in which FnBP-c binds fibronectin and host uptake depends on β1 integrin and FAK signalling; internalized bacteria localize to LAMP-1-positive compartments. These findings identify a potential intracellular niche, but whether *fnbC* predicts invasion across the broader species, or whether this niche promotes immune evasion and persistence in the bovine mammary gland, remains to be tested. We further show that intracellular strain 4444 was protected from several clinically relevant antibiotics in our cell-culture model despite susceptibility in broth culture. This result provides a plausible mechanism for reduced antimicrobial efficacy during treatment of infection, although its contribution to treatment failure in cattle requires in vivo investigation.

This work indicates that the overall route of invasion used by *S. chromogenes* resembles that described for *S. aureus* and *Streptococcus pyogenes*: bacterial interaction with fibronectin engages host β1 integrin and activates FAK-dependent internalization (24, 47, 48). Structural modelling suggests that *S. chromogenes* FnBP-c shares only regional similarity with *S. aureus* FnBP-A, centred mainly on the fibrinogen-binding A domains (Fig. 5). Although not experimentally tested here, sequence conservation between the A domains of *S. aureus* FnBP-A/B and *S. chromogenes* FnBP-c suggest fibrinogen is bound between two IgG-like subdomains (N2 and N3; see Fig. 5), where fibrinogen is bound by a dock, lock and latch mechanism (49). For fibronectin binding, in FnBP-A/B, fibronectin-binding repeats lie within an intrinsically disordered region and engage the amino-terminal ^1–5^F1 modules of fibronectin forming a tandem β-zipper (38, 50). Formation of this extended complex is important for β1-integrin engagement and FnBP-mediated uptake. The corresponding region of FnBP-c, that is, between the A domain and the LPXTG cell wall sorting motif, possesses similarly disordered structure, but lacks primary sequence similarity with FnBP-A/B. Nonetheless we identified D-repeat-like acidic tandem arrays containing six repeat sequences, labeled R1 to R6, spaced close enough to one another such that consecutive units overlap (Fig. 5). Modeling of this region onto the ^2-5^F1 region of fibronectin demonstrated a tandem β-zipper akin to that found in the binding of *S. aureus* FnBP-A/B with fibronectin (38, 39). These models showed high confidence (Fig. 5D) and suggest an experimentally testable model to validate the interaction of *S. chromogenes* FnBP-c with fibronectin.

Growth-phase-dependent surface expression of FnBP-c appears to be similar between *S. aureus* and *S. chromogenes*. Indeed, both species encode for an *agr* quorum-sensing system (42) and show reduced invasion in stationary phase (51) (Fig. 6). The SaeRS two-component regulatory system, required in *S. aureus* for expression of *fnbAB*, is absent in strains of *S. chromogenes* (42), highlighting the likelihood of differences in regulation of fibronectin binding between the two species of staphylococci. Regulation of *fnbAB* transcription, and moreover surface expression changes via proteases of FnBP-A/B, is complex in *S. aureus*. Indeed, no fewer than a half dozen regulators control transcription and post-translational events leading to changes in FnBP-A/B surface expression in response to a number of different environmental and nutritional cues (40, 52–57). The reduced FnBP-c-dependent invasive capability of *S. chromogenes* may reflect both quorum-sensing-dependent transcriptional regulation and protease-dependent alterations in surface exposure. Proteolytic shedding of surface adhesins has been observed in *S. aureus* (40, 58, 59), and extracellular protease activity has been reported in *S. chromogenes*, including maximal activity in early stationary phase (60). Mechanisms underlying transcriptional regulation and surface processing are the subjects of ongoing studies in the laboratory.

The broad distribution and high sequence conservation of *fnbC* across three of the four lineages of *S. chromogenes* - comprising approximately 77% of the genomes examined, suggest that the gene is stably maintained in much of the species. Because adhesion can promote colonization and infection, FnBP-c may contribute to interactions with bovine tissues. Indeed, we showed this to be the case for the bovine cell lines used in this study (Fig. 1, S1). *S. chromogenes* is commonly associated with cattle and is recovered less frequently from environmental sites than some other coagulase-negative staphylococci. However, the present genome collection does not establish whether *fnbC* is associated with bovine origin, mastitis status, geography, or another ecological variable independently of lineage. Testing that possibility will require isolate-level metadata, sampling that adequately represents environmental and host-associated populations and analyses that account for population structure. Lineage 2, in which *fnbC* was absent, may differ ecologically from the other lineages, but its reservoir and colonization behaviour cannot be inferred from the current data.

The ability to invade and reside within host epithelial and endothelial cells presumably allows *S. chromogenes* to avoid immune detection by professional phagocytes, as well as providing protection from antibiotic challenge in animals undergoing treatment for infection, be it from *S. chromogenes* or another microbe. Here we have shown that residence within cells protects against an array of clinically relevant antibiotics at concentrations well above their determined MIC (Fig. 7). Importantly, erythromycin is known to accumulate within host cells and is effective at eliminating other intracellular bacteria (61), but macrolide type antibiotics are also known to have reduced activity in acidic conditions (62, 63). It is therefore likely that residence within the LAMP-1 positive late endosomes (Fig. 1D), rather than the cytoplasm, offers protection to *S. chromogenes* against treatment with macrolide antibiotics such as erythromycin. Additionally, cephalexin is known to poorly cross membranes into host cells and tissues (64), so for the purposes of this study the cephalexin was prepared as a suspension in dimethyl sulfoxide (DMSO), which is known to increase diffusion of molecules across cell membranes (65). Even when administered in DMSO for extended periods of time the cephalexin was insufficient to eliminate intracellular *S. chromogenes* (Fig. 7C). This work demonstrates that several of the current front-line treatments for bovine mastitis are insufficient to eliminate intracellular *S. chromogenes* even when administered at high concentrations in optimal conditions. Future work to identify more effective antibiotic options and treatment strategies against intracellular *S. chromogenes* could help to reduce the burden and persistence of infections.

In summary *S. chromogenes* is an important cause of bovine mastitis that can invade and reside within host cells. This intracellular niche ostensibly provides protection against immune detection contributing to the often-subclinical nature of *S. chromogenes* infections. Additionally, a panel of antibiotics utilized as front line treatments for mastitis were unable to eliminate intracellular *S. chromogenes.* The failure of front-line treatment is likely a major factor in persistence of *S. chromogenes* infections as the surviving bacteria, some of which may be in the form of an intracellular reservoir, could conceivably re-seed the infection post-antibiotic treatment. Importantly, the study provides a mechanistic basis for investigating intracellular *S. chromogenes* as a potential contributor to persistent mastitis. This work emphasizes the importance of understanding host pathogen interactions when determining antibiotic choice and treatment strategy to effectively resolve bovine mastitis infections.

## MATERIALS AND METHODS

### Bacterial strains and culture conditions

*S. chromogenes and S. aureus* strains used in this study are listed in Table 2. Bacteria were routinely cultured at 37 °C in liquid tryptic soy broth (TSB) (multicell, Wisent Inc., Canada) with shaking overnight at 220 rpm or on solid TSB agar (TSA) plates with 1.5% (w/v) agar. *S. aureus* strains carrying the plasmids listed in Table 2 were cultured with the addition of 10 μg/mL chloramphenicol, and plasmid-based gene expression was induced using 250 ng/ml anhydrotetracycline (aTc).

**Table 2.** Bacterial strains and plasmids used in this study.

| **Strain** | **Description** | **Source** |
|---|---|---|
| 278 | ATCC43764 *S. chromogenes* type strain | Lab Strain |
| 4014 | *S. chromogenes* isolate | S. Weese |
| 4015 | *S. chromogenes* isolate | S. Weese |
| 4444 | *S. chromogenes* subclinical mastitis isolate SNUC-114 | J. De Buck |
| 4445 | *S. chromogenes* clinical mastitis isolate SNUC-1381 | J. De Buck |
| 4446 | *S. chromogenes* subclinical mastitis isolate SNUC-1261 | J. De Buck |
| USA300 | *S. aureus* WT LAC strain lacking both *spa* and *sbi* genes | Lab Strain |
| Δ*fnbAB* | *S. aureus* LAC *spa sbi fnbAB* | Lab Strain |
| **Plasmid** | **Description** | **Source** |
| pALC2073 | Tetracycline inducible shuttle vector; CmR in *S. aureus* Δ*fnbAB* | (85) |
| pRMC2 | Tetracycline inducible shuttle vector; CmR in *S. aureus* Δ*fnbAB* | (86) |
| p*fnbC* | *fnbC* gene from 4444 cloned into pRMC2 | This study |
| p*sdrG-44* | *sdrG*-like gene from 4444 cloned into pALC2073 | This study |
| p*sdrG-45* | *sdrG*-like gene from 4445 cloned into pALC2073 | This study |
| p*sdrG-46* | *sdrG*-like gene from 4446 cloned into pALC2073 | This study |

### Whole genome sequencing and genomic characterization

The *S. chromogenes* isolates used in this study, SNUC-114 (4444), SNUC-1381 (4445), and SNUC-1261 (4446), were grown overnight in 5 mL TSB at 37°C with shaking. Genomic DNA was extracted using the Monarch HMW DNA Extraction Kit for Tissue (New England Biolabs, Ipswich, USA), with a pre-lysis in 200 µg/mL lysostaphin at 37°C for 1 h. DNA purity was assessed using a NanoDrop One UV-Vis spectrophotometer, and DNA concentration was measured using a Qubit Flex Fluorometer with the Qubit 1X dsDNA HS Assay Kit (Invitrogen, Thermo Fisher Scientific, Waltham, USA).

Whole-genome sequencing (WGS) of isolates 4444, 4445, and 4446 was performed using an Oxford Nanopore Technologies (ONT) MinION Mk1C with an R10.4.1 flow cell. Genomic DNA was barcoded using the Rapid Barcoding Kit 24 V14 (SQK-RBK114.24) and sequenced for 20 h. Reads were basecalled using MinKNOW (v6.0.14) (ONT, Oxford, UK) with the fast basecalling model, adapter-trimmed using Porechop (v0.2.4) (github.com/rrwick/Porechop), and filtered using Filtlong (v0.3.1) (github.com/rrwick/Filtlong) to retain reads ≥1 kb, with the lowest-quality 10% of reads discarded.

Publicly available *S. chromogenes* genomes were identified from the NCBI Sequence Read Archive (SRA) on July 21, 2026. Of 490 experiments identified, 474 runs generated using Illumina or ONT sequencing were retained, representing 444 unique genomes at the BioSample level. Thirty genomes had paired Illumina and Nanopore data. Two runs lacking sequence data were excluded, leaving 442 genomes for quality control. Illumina reads were adapter-trimmed and quality-filtered using fastp (v1.3.6) (66). Nanopore reads were quality-controlled as described above. Genomes with Illumina data were retained where they had an estimated sequencing depth ≥30× and ≥80% of bases at Q30 or higher, resulting in 436 SRA genomes retained. Together with isolates 4444, 4445, and 4446, the final dataset comprised 439 genomes. Accession numbers for publicly available sequencing data included in the final dataset are provided in Table S1.

Nanopore-only genomes were first assembled using Autocycler (v0.7.0) (67) with the autocycler_full.sh pipeline. The remaining genomes were processed using Bactopia (v4.1.0) (68) for assembly and downstream genomic analyses. A core-genome alignment was generated using Panaroo (69) through Bactopia’s pangenome workflow. Recombinant regions were identified and masked using ClonalFrameML (70), and a maximum-likelihood phylogeny was inferred using IQ-TREE2 (v2.4.0) (71). Lineage assignments were determined using PopPUNK (v2.7.8) (72) with the Bayesian Gaussian mixture model.

#### Gene identification and comparative genomic analysis

Gene presence/absence was assessed by mapping reads to the nucleotide sequence of the gene of interest from the *S. chromogenes* 4444 (SNUC-114) whole-genome sequencing project (NCBI accession PZCJ00000000.1). The target sequence corresponded to PTG18733.1, annotated as hypothetical protein BU641_10080. Illumina reads were mapped using BWA-MEM (v0.7.19-r1273) (73), while Nanopore reads were mapped using minimap2 (v2.31-r1302) (74). Genes were considered present when ≥95% of the reference sequence was covered at a minimum depth of 5×, as determined using samtools depth. Gene conservation was assessed by generating consensus sequences from the BAM files produced during read mapping using samtools, followed by multiple sequence alignment with MAFFT (v7.526) (75) and calculation of pairwise SNP distances using snp-dists (v0.8.2) (github.com/tseemann/snp-dists). Downstream genomic analyses and data processing were performed in R (v4.5.2).

To examine the genomic context of *fnbC*, the gene and its flanking genes were identified in the *S. chromogenes* 4444 long-read assembly, and the corresponding locus was compared across all assemblies. The flanking genes were identified by BLASTn (BLAST+ v2.17.0+), and their genomic arrangement was examined to determine whether *fnbC* was present between them. Assemblies in which the flanking genes occurred on separate contigs were excluded from this analysis.

#### *In silico* screen for surface-anchored proteins in *S. chromogenes* genomes

We performed an *in silico* screen on deduced amino acid sequences from the genomes of each strain to identify surface-anchored proteins that might contribute to differential invasion between *S. chromogenes*. Sequences were first queried using FIMO (76) for LPXTG motifs near the C-termini, then through SignalP to identify those with N-terminal Sec peptides. Designated “hits” containing an N-terminal Sec or alternative Sec pathway peptide, C-terminal LPXTG, hydrophobic region, and basic tail were then analyzed using InterProScan to identify functional domains.

### FnBP-c protein structure prediction analysis and mapping to fibronectin

The FnBP-c sequence (1034 aa) was accessed from Uniprot (A0ABX5I7L2). Domain boundaries in Fig. 5A were assigned from InterPro signature matches: the YSIRK signal-peptide domain from IPR005877/TIGR01168, the N2 subdomain from the CATH-Gene3D fibrinogen-binding domain assignment G3DSA:2.60.40.1280, the N3 subdomain from Pfam PF10425 (SdrG_C_C), and the LPXTG motif from Pfam PF00746. Fibronectin-binding repeats were located with profile HMM searches (HMMER 3.4) using Pfam PF02986 together with profiles built from the fibronectin-binding repeats of *S. aureus* FnBPA and FnBPB, and repeat boundaries were set by transferring the F1-module-binding motif register from the crystal structures of FnBPA peptides bound to fibronectin type-1 module pairs (PDB 2RKY, 2RKZ, 2RL0, 3CAL), defining a 38-residue footprint with ^5^F1, ^4^F1, ^3^F1 and ^2^F1 motifs at fixed offsets. Pairwise identities were calculated over the full 38 residues using ClustalOmega. Complexes of each repeat with human fibronectin type-1 modules 2-5 (UniProt P02751, residues 62–241) were predicted with ColabFold 1.6.3 (commit 23a0b96) using the AlphaFold2-multimer v3 weights, MMseqs2 UniRef+Environmental alignments in unpaired_paired mode with greedy pairing, five models, three recycles, one seed, no structural templates and no energy relaxation. Models were ranked by the multimer score. Structures were rendered in UCSF ChimeraX, coloured by chain in Fig. 5C and by the pLDDT value stored in the B-factor column in Fig. 5D using the AlphaFold Protein Structure Database confidence bands (very high > 90, confident 70–90, low 50–70, very low < 50).

### Construction of expression vectors

The plasmids constructed for this study, listed in Table 2, were generated using the cloning primer sets listed in Table S2. In brief, the vector backbones and gene inserts were PCR amplified and then assembled using the NEBuilder HiFi DNA assembly kit (New England Biolabs) as per the manufacturer protocol. After assembly the constructs were transformed into *E. coli* DH5a, then passaged through *S. aureus* RN4220, and ultimately expressed in the *S. aureus* Δ*spa*Δ*sbi*Δ*fnbAB* background.

### Bacterial protein isolation and SDS PAGE

Strains were inoculated into 25 mL flasks of TSB, grown to exponential phase and then normalized to an OD_600_ of 6.0. The bacteria were pelleted and washed with sterile PBS and resuspended in 0.5 mL of 50 mM Tris-HCl supplemented with 30% raffinose (w/v), 200 μg of lysostaphin, and 5 μL of a protease inhibitor cocktail (cOmplete, mini EDTA free, Sigma). The suspension was incubated at 37 °C for 30 min before being centrifuged at 6000 × *g* for 20 min. The supernatant was transferred to a new tube and frozen at -20 °C. To prepare bacterial whole cell lysates strains were inoculated into 5 mL culture tubes of TSB, grown to exponential phase and normalized to an OD_600_ of 1.0 in PBS. The bacteria were pelleted and resuspended in 75 μL of lysis buffer (25 mM Tris-HCl, 50 mM glucose, 150 mM NaCl, EDTA, pH=8.0) supplemented with 50 μg lysostaphin and incubated at 37 °C for 1 h and then frozen at -20 °C. To analyse the secreted protein profiles, strains were grown to exponential phase in TSB and normalized to an OD_600_ of 6.0. The bacteria were pelleted and the supernatant was transferred to a new tube, mixed with an equal volume of 20% trichloroacetic acid (TCA) (w/v) and incubated overnight at 4 °C. Samples were then centrifuged for 30 min at 5000 × *g*, the pellets were washed with 500 uL ice cold 70% ethanol (v/v) and again spun at 5000 × *g* for 30 min. The supernatant was removed and samples were allowed to air dry completely before being resuspended in 50 mM tris-HCl and frozen at -20 °C. All frozen protein samples were thawed and mixed with Laemmli buffer at a 4:1 (sample:buffer) ratio, boiled for 10 min and run on 12% SDS-PAGE gels for 1.5 h at 150 V and 500 mA.

### Fibronectin binding assay

The procedure was essentially performed as previously described (77–79). Various amounts of fibronectin were added to wells of a MaxiSorp 96-well plate (Thermo Fisher) and incubated at 4 °C for 18 h to coat the wells, which were then blocked with 10% (w/v) skim milk in phosphate-buffered saline for 2 h at room temperature. Meanwhile, exponential phase bacterial cultures were washed and normalized to an OD_600_ of 1.0, and 100 μL was added to each well for 1 h at room temperature with gentle rocking. Each well was washed twice with 200 μL sterile PBS, then stained with 100 μL of 0.4% (w/v) crystal violet for 10 min, followed by another 2 washes with 200 μL PBS. The remaining crystal violet was extracted from the fibronectin-bound bacteria with 100 μL of 10% (v/v) acetic acid and quantified by measuring the OD_590_ of each sample.

### Mammalian cell culture conditions

Human microvascular endothelial cell line -1 (HMEC-1) cells were purchased from the ATCC and maintained in MCDB 131 media supplemented with 10% fetal bovine serum (FBS) (v/v), 10 mM glutamine, 1 μg/mL hydrocortisone, and 10 ng/mL epidermal growth factor (EGF). Human embryonic kidney 293T cells were purchased from the ATCC and maintained in Dulbecco’s modified Eagle’s medium (DMEM) supplemented with 5% FBS (v/v). MDBK cells are a bovine kidney epithelial cell line from a healthy adult steer. These cells were maintained in EMEM with 10% FBS. EBTR cells are a bovine fibroblast-like cell line derived from the tracheal tissue of a normal embryonic bovine. These cells were maintained in EMEM with 10% FBS and MEM NEAA. All cell lines were maintained at 37 °C with 5% CO_2_ and passaged every 2-3 days for approximately 30 passages before being replaced with fresh cells. When necessary, cells were treated with the FAK inhibitor PF57 at 20 µM, the β1 integrin blocking P5D2 antibody (∼23 μg/mL; Developmental Studies Hybridoma Bank) at 1 in 20 dilution or an anti-GFP (∼56 μg/mL; Developmental Studies Hybridoma Bank) isotype control at 1 in 20 dilution in tissue culture media.

### Binding and invasion assay

Mammalian cells were seeded into 12-well tissue culture treated plates with media containing FBS and allowed to adhere and grow to confluence overnight. On the day of the binding and invasion assays, bacterial strains were subcultured in TSB and grown to exponential phase, or taken from stationary phase overnight TSB cultures, then normalized to an OD_600_ of 1.0. The bacteria were then diluted to a multiplicity of infection (MOI) of 20 in serum free tissue culture media and added to the host cells. The plates were then spun at 277 × *g* for 2 minutes to ensure contact between the bacteria and mammalian cells. Afterwards the plates were incubated at 37 °C with 5% CO_2_ for 30 min to allow for attachment and uptake of the bacteria. After the 30-minute incubation each well was washed twice with 1 mL of PBS to remove any unbound or loosely bound bacteria and select wells were lysed with 0.1% Triton-X100 (v/v) and plated to determine the total number of bacteria attached to the mammalian cells. To measure invasion the remaining wells were treated with 150 μg/mL gentamicin for 1 hour at 37 °C with 5% CO_2_ to eliminate any remaining extracellular bacteria. The gentamicin treated wells were each washed twice with 1mL of PBS, then lysed with 0.1% (v/v) Triton-X100 and plated to determine the number of intracellular bacteria for each strain.

### Fluorescence staining

When performing invasion assays the bacteria and host cells were labelled with fluorescent stains and/or antibodies as needed for visualization with fluorescent microscopy. Prior to the invasion assays bacteria could be labelled with eFluor-670 at 1.25 μM in PBS for 5 min, then washed with 1mL of TSB to quench any unreacted dye. Additionally, the eFluor-670 labelled bacteria could be surface labelled with 0.1 mg/mL succinimidyl ester biotin in PBS (pH=8.0) for 10 minutes. The addition of succinimidyl ester biotin, allowed for post-invasion staining with TRITC-streptavidin, at 0.2 μg/mL in PBS for 5 min, which would be excluded from intact HMEC-1 cells and therefore label only the remaining extracellular bacteria. Furthermore, following the gentamicin treatment, infected cells were washed and maintained in ice cold PBS for 5 minutes then stained with TMR-WGA at 1 μg/mL in cold PBS for an additional 5 min to label the HMEC-1 cell membrane. The HMEC-1 cells were then fixed with 4% (w/v) paraformaldehyde (PFA) for 20 min after which, they were permeabilized with 1 mL 0.1% (v/v) Triton-X100 for 5 min. Following permeabilization the cells were blocked in 10% (w/v) skim milk for 2 h then stained with a mouse anti-human LAMP-1 primary antibody (clone H4A3) at a 1 in 100 dilution of hybridoma supernatant (43-59 µg/mL, Developmental Studies Hybridoma Bank) for 1 hour then a goat anti-mouse AF488-secondary antibody at 0.75 μg/mL for 1 hour.

### Confocal Microscopy

Fluorescently labelled cells and bacteria were imaged using a Zeiss LSM 880 confocal microscope in the Imaging pathogens for knowledge translation (ImPaKT) facility at the University of Western Ontario. The microscope is equipped with argon (458 nm. 488 nm, 514nm), diode 405-30 (405nm), DSPSS 561-10 (561nm) and HeNe633 (633nm) lasers along with an X-Cite LED (EXELITAS Technologies) light source for epifluorescence. The microscope is controlled by the Zen Black software (Zeiss). Coverslips with PFA-fixed samples were mounted on microscope slides using Prolong Diamond Antifade mountant (Invitrogen) and images were acquired using the x63 objective with the use of a 2x zoom function as needed. Images were cropped following contrast enhancement with a gamma value of 1, and 10 μM scale bars were added using Fiji in ImageJ (80).

### Minimum inhibitory concentration testing

Two-fold dilution series of clinically used antibiotics were prepared within 13 mL polypropylene tubes containing 1 mL volumes of Mueller Hinton broth along with a no antibiotic control tube. Afterwards, overnight cultures of *S. chromogenes* 4444 were washed and normalized to an OD_600_ of 1.0 in sterile saline. Next, 10 μL of the normalized culture were inoculated into each tube and grown for 24 h at 37°C with shaking at 220 rpm. Following this incubation, 200 μL of each sample was loaded into a clear bottom 96-well plate and the OD_600_ was measured using a Synergy HTX plate reader with the Gen5 3.17 software to determine the lowest concentration of each antibiotic that prevented detectable growth of the bacteria. While this is a non-standard assay for MIC determination, with no reference to CLSI VET01, the assay was simply used to set working concentrations for the antibiotic protection assay.

### Antibiotic protection assay

*S. chromogenes* 4444 was used to invade HMEC-1 seeded in 12 well plates as previously described; however the cells were not lysed following the gentamicin treatment. Instead, wells were subject to a variety of clinically relevant antibiotics (81–83), which were added to wells for 3 or 6 hours. Cells were treated with lincomycin, erythromycin and augmentin (5:1) at 500X their MIC against *S. chromogenes* 4444, while cephalexin, ceftiofur and cephapirin were tested at 100x their MICs. The cells were treated with each antibiotic along with a paired control containing the antibiotic and the addition of 0.01% Triton X-100 (v/v) to permeabilize the host cells exposing intracellular bacteria to the antibiotic. The Triton X-100 only controls were used to demonstrate that permeabilization alone does not kill bacteria or confound bacterial recovery. After the 3- or 6-hour treatments the supernatants, containing any possible extracellular bacteria, were collected and remaining cells were lysed with 0.1% Triton X-100 (v/v), to collect the remaining intracellular bacteria. The supernatants were pelleted and the pellet was resuspended with the paired lysate to combine the total bacterial population for each sample. Each sample was pelleted and washed twice with PBS to remove the residual antibiotics before plating on TSA to determine the number of viable bacteria in each sample.

### Statistical analysis

Data are presented as means +/-standard deviations (SD). For statistical analyses used throughout this study, *n* is defined as the number of biological replicates. All statistical analyses and graph production were done through GraphPad Prism (GraphPad Software, La Jolla, CA) and are identified in Figure Legends.

## Data availability

The Oxford Nanopore sequencing reads generated in this study for *S. chromogenes* isolates SNUC-114 (4444), SNUC-1381 (4445), and SNUC-1261 (4446) have been deposited in the NCBI Sequence Read Archive under BioProject Accession PRJNA1555211.

## ACKNOWLEDGMENTS

These studies were supported by Discovery Grant (to D.E.H.) from the Natural Sciences and Engineering Research Council. The authors wish to thank Dr. Frank van der Meer (University of Calgary) for the kind gift of the bovine cell lines used in this study. We thank members of the Heinrichs laboratory for critical reading of the manuscript and for engaging and informative discussions throughout the study.

## SUPPLEMENTARY FIGURE

**FIG S1:**
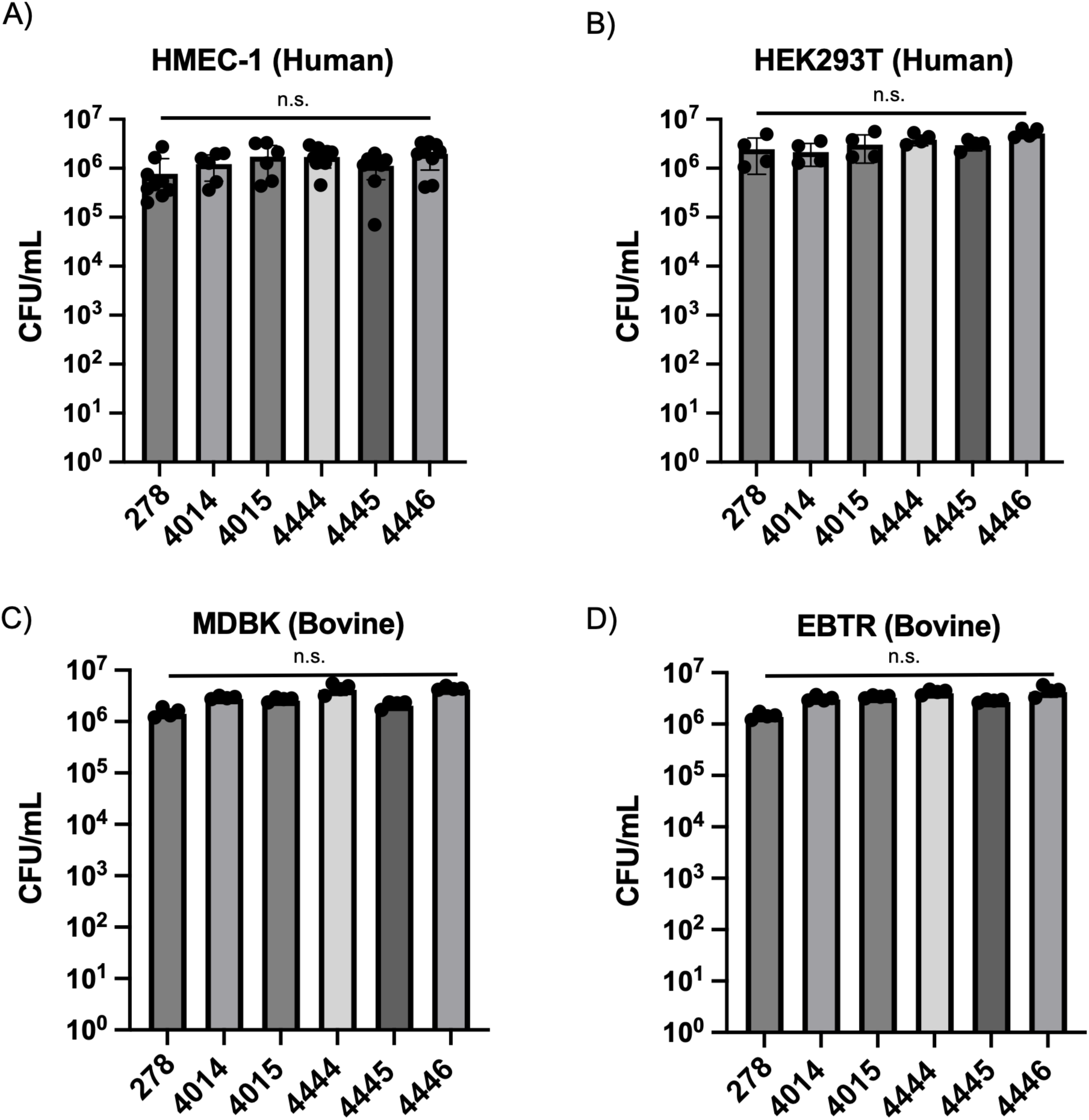
All *S. chromogenes* strains bound to epithelial and endothelial cells. HMEC-1(A), HEK293T (B), MDBK (C) and EBTR (D) cells were exposed to exponential phase *S. chromogenes* at an MOI of 20 for 30 min before being washed twice with PBS to remove any unbound bacteria. Cells were then lysed with Triton X-100 and the number of bound bacteria was determined. Data are shown as the mean +/-SD where n≥6 biological replicates for panel A, and n=4 biological replicates for panels B-D. Statistical significance was determined using a one-way ANOVA with a multiple comparison where ns=not significant.

**FIG S2:**
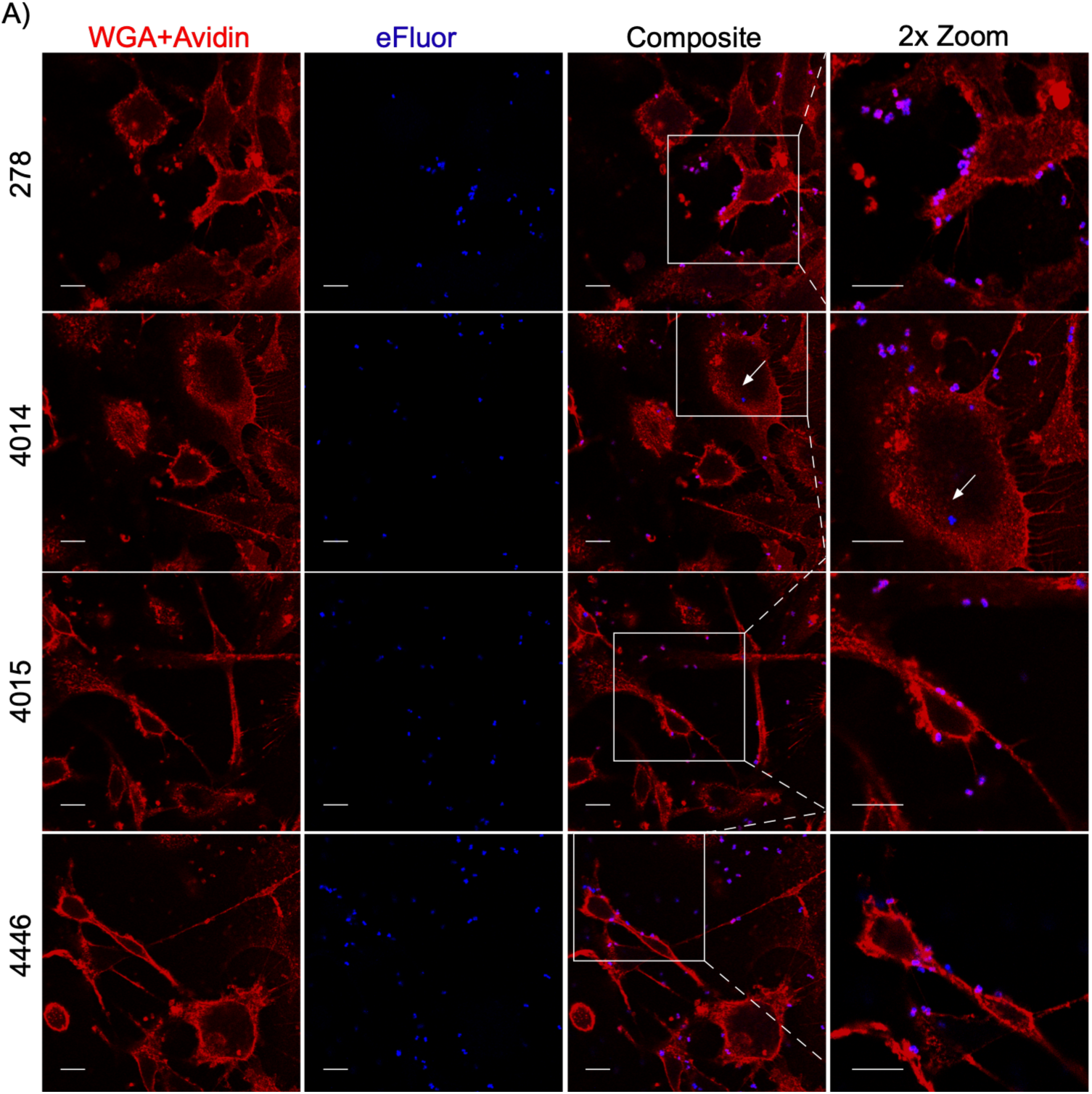
*S. chromogenes* exhibits strain dependent invasion of HMEC-1 cells. Representative confocal micrographs of HMEC-1 cells incubated with *S. chromogenes* strains 278, 4014, 4015, and 4446 are shown. As before, HMEC-1 cells were labelled with TMR-WGA (red) and incubated with *S. chromogenes* that were labeled with eFluor-670 (blue) and SE-biotin. The remaining extracellular bacteria were co-stained with TRITC-avidin (red). White boxes indicate the areas shown in the 2x zoom panels and white arrows point to intracellular *S. chromogenes*.

**FIG S3:**
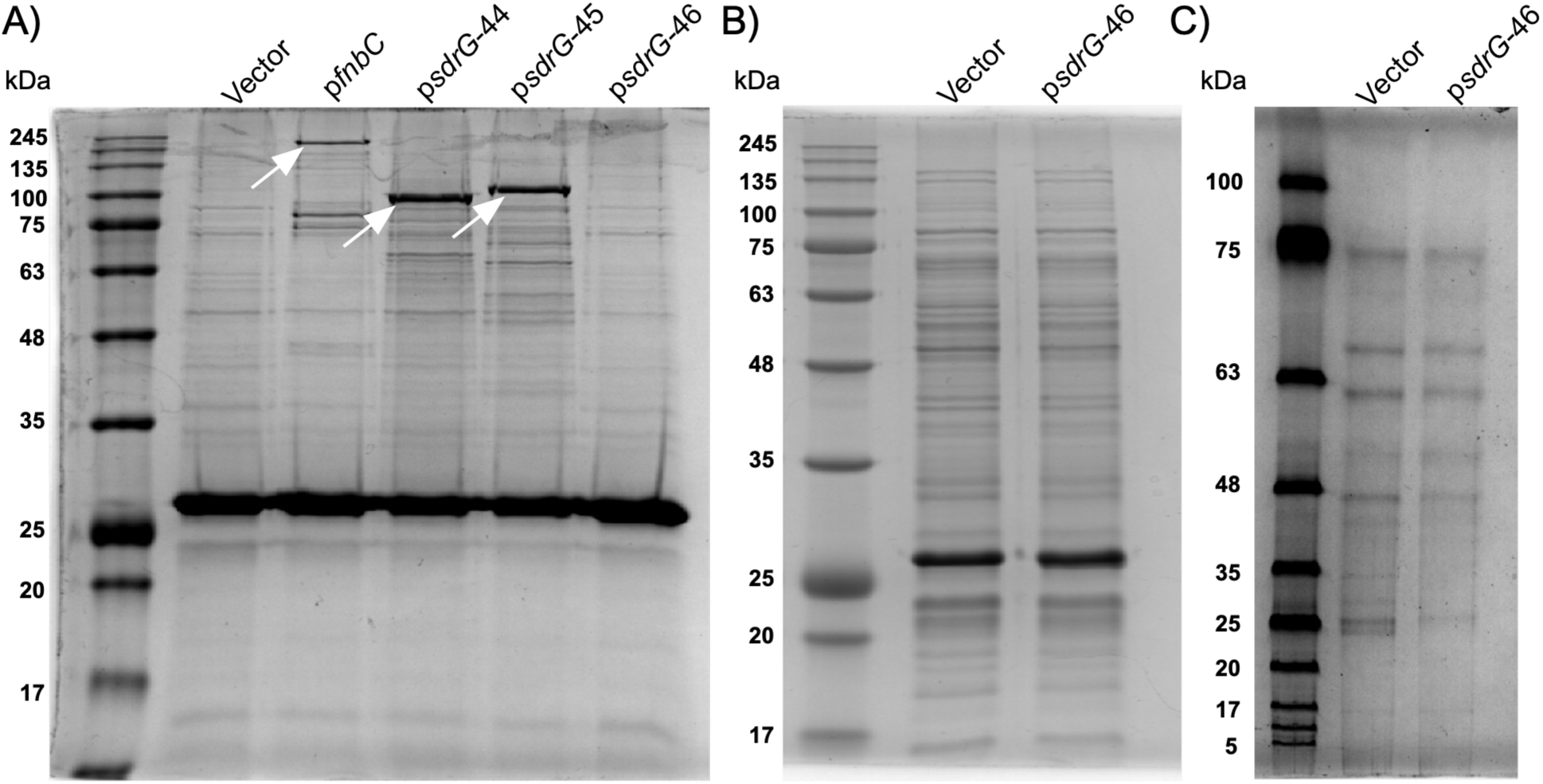
Expression of cell wall anchored proteins cloned from *S. chromogenes*. (A) shows cell wall anchored protein preparations for each strain with the *S. chromogenes* proteins indicated by white arrows. (B) shows whole cell lysates and (C) shows the secreted protein profiles for the p*sdrG*-46 clone and vector control. All gels are 12% SDS-PAGE gels, 1.5 mm thick, and ran at 150 V, 500 mA for 90 min before being stained with Coomassie for 45 min and destained overnight.

---

**Table S2.**
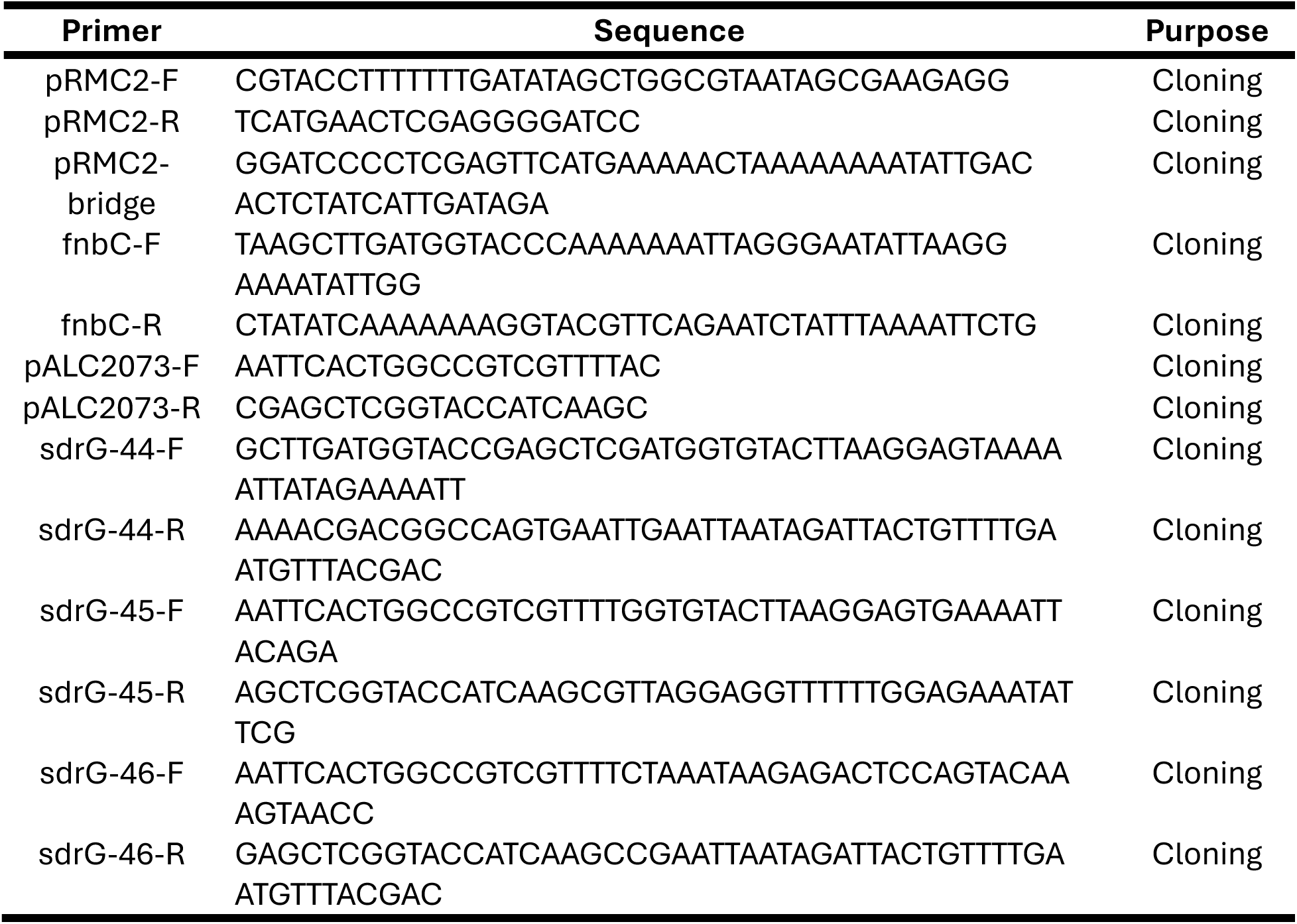
Oligonucleotides used in this study.

